# Mood Symptom Network Structure in Traumatic Brain Injury: A Comparison with Matched Controls

**DOI:** 10.64898/2026.12.01.770570

**Authors:** Charles Havill, Toby Engelking, Tom Manly

**Affiliations:** School of Psychology, University of Sussex, United Kingdom; Medical Research Council Cognition and Brain Sciences Unit, University of Cambridge, United Kingdom

**Keywords:** Brain Injuries, Traumatic, Depression, Depressive Disorder, Mental Health, Anxiety, Network Analysis

## Abstract

**Objective:** Traumatic brain injury is associated with an increased risk of anxiety and depression, yet it remains unknown whether these conditions reflect a distinct organisation of symptoms following injury or the same symptom architecture observed in the general population. We compared anxiety and depression symptom networks in individuals with and without a history of traumatic brain injury.

**Method:** Data were drawn from the Cambridge Centre for Ageing and Neuroscience cohort. Individuals reporting a head injury involving loss of consciousness (n = 267) were compared with a non-traumatic brain injury sample (n = 267) matched on age, sex, education, ethnicity, and premorbid intelligence. Symptom networks were estimated from Hospital Anxiety and Depression Scale items using Gaussian graphical models based on Spearman correlations and compared using the Network Comparison Test. Sensitivity analyses included a symptom-matched comparison sample.

**Results:** Individuals with traumatic brain injury reported higher depressive symptoms but similar anxiety symptoms. There was no evidence that traumatic brain injury was associated with altered symptom organisation. Network comparison tests found no significant differences in network structure between matched groups. Findings were replicated across sensitivity analyses, although the representative comparison sample showed lower connectivity than the traumatic brain injury group.

**Conclusions:** Although individuals with traumatic brain injury reported depressive symptoms, their anxiety and depression symptom networks were similar to those of matched controls. These findings challenge the assumption that traumatic brain injury produces a distinct organisation of mood symptoms and suggest that elevated difficulties after injury are not accompanied by alterations in symptom architecture.

## Introduction

Traumatic brain injuries (TBI) are defined as injuries caused by a blow, bump, jolt, or penetrating force to the head that disrupt normal brain functioning (Gardner & Zofante, 2016). TBI represent one of the leading causes of death and disability worldwide, with an estimated 331–412 per 100,000 individuals sustaining a TBI each year (James et al., 2019). Approximately 80% are classified as mild traumatic brain injuries (mTBI), 11% as moderate and 8% severe (Dewan et al., 2018). Across all severities, symptoms can include physical, cognitive, behavioural and emotional problems (MHPs; Ayton et al., 2024; Blennow et al., 2016). These individuals are also at increased risk of developing mental health problems (Ayton et al., 2024; Delmonico et al., 2022; Howlett et al., 2022). Emerging network research suggests particular symptoms are unusually prominent after brain injury — worry and difficulty relaxing after moderate-to-severe TBI, and slowed thinking after mTBI (Carmichael et al., 2023; Shi et al., 2026). However, without a comparison group, it is unclear whether these symptom patterns are genuinely distinctive to TBI. This study addresses that question directly.

Depression and anxiety are the most frequently reported MHPs following TBI (Howlett et al., 2022), though estimates vary due to inconsistent diagnostic criteria (Nguyen et al., 2016). Meta-analytic findings indicate a 1.9-fold increased likelihood of anxiety disorders (Dehbozorgi et al., 2024) and roughly twofold greater odds of depression relative to the general population (Choi et al., 2022; Perry et al., 2016). This elevated risk likely reflects a complex mix of biological, psychological and environmental factors that overlap with demographic and cognitive variables, making it essential to account for confounding when comparing TBI and non-TBI groups.

Several demographic and cognitive factors place people at similar risk for both TBI and MHPs. Younger age is associated with greater odds of both MHPs (Arias de la Torre et al., 2021; Ferrari et al., 2013) and TBI (Trefan et al., 2016), as is ethnic minority background, which is linked to elevated risk of both MHPs (Corfield et al., 2016; Weich et al., 2004) and TBI (Corfield et al., 2016). Higher education and pre-morbid IQ instead appear protective against both MHPs (Batty et al., 2006; Chua et al., 2024) and TBI (Demellweek et al., 2002; Humphries et al., 2020). Sex is the exception: women face greater risk of MHPs (Martín-Merino et al., 2010) but are less likely to sustain a TBI (Lawrence et al., 2016). Because these factors can inflate, mask, or reverse an apparent TBI–MHP association, any comparison between groups must account for them directly — as must the choice of outcome measure, addressed next.

The current study assessed MHPs using the Hospital Anxiety and Depression Scale (HADS; Fox et al., 2026; Zigmond & Snaith, 1983), designed to minimise confounding symptoms from physical illness — a feature relevant to TBI, since the scale excludes somatic symptoms (e.g. fatigue, sleep disturbances, headaches) that overlap with common TBI sequelae, reducing the likelihood that injury-related symptoms inflate estimates of psychological distress (Whelan-Goodinson et al., 2009).

The nature of the sample is equally important: many TBI studies recruit from hospital records, offering a limited view of outcomes in the wider population, since many people — particularly with mTBI — never seek medical care (Nguyen et al., 2016). Findings from clinical cohorts may therefore not generalise to the general population; studies recruiting through self-reported TBI history provide a valuable complement.

The current study used data from the Cambridge Centre for Ageing and Neuroscience Study (CamCAN; Shafto et al., 2014), a large, non-clinically ascertained cohort (n=2701) spanning ages 18–87 (Shafto et al., 2014). Within this sample, 309 individuals (11.4%) reported a head injury involving loss of consciousness and were classified as the TBI group. Because CamCAN also includes a large, contemporaneously recruited sample from the same region, TBI and non-TBI groups could be closely matched on demographic and cognitive factors associated with both TBI risk and mental health outcomes, enabling a well-controlled comparison of symptom structure.

Research on the mental health consequences of TBI has generally used standard diagnostic categories (e.g. anxiety and depression). These are widely recognised, but rest on an implicit assumption that symptoms are simply indicators of an underlying disorder — an assumption increasingly challenged by approaches that instead conceptualise mental health problems as interactions between individual symptoms, rather than as expressions of a unitary underlying condition (Briganti et al., 2024; Fried et al., 2017).

This perspective conceptualises symptoms as interacting processes that maintain psychological distress — for example, poor sleep may reinforce low mood (Chen et al., 2025). Such models facilitate a focus on transdiagnostic features that accommodate heterogeneity within diagnostic groups (Fried & Nesse, 2015). This is particularly relevant to TBI, where common outcomes such as apathy (Worthington & Wood, 2018) and psychomotor symptoms (Santos et al., 2021) also occur in depressive disorders — a symptom-level (network) approach allows these to be characterised by their associations with other symptoms, rather than assumed to reflect a single underlying condition.

Network analysis provides both a theoretical framework and statistical tool for modelling psychopathology from self-reported symptom data. Symptoms are represented as nodes and their connections as edges (Borsboom & Cramer, 2013), representing the unique association between two symptoms after controlling for all others in the network — conditional dependence, rather than a shared underlying cause. Examining this structure allows researchers to characterise how symptoms cluster and interact.

Node-, edge- and network-level metrics are used to characterise these structures. Centrality indices quantify how strongly a symptom is connected to others in the network (Bringmann et al., 2019), commonly indexed by expected influence (EI); edge weights reflect the strength of partial correlation between symptom pairs (Borsboom & Cramer, 2013). Global metrics such as density and global strength describe the network’s overall connectivity (van Borkulo et al., 2023).

Network approaches may be particularly well suited to TBI populations, where diffuse neuropathology and variable recovery trajectories produce highly heterogeneous clinical presentations. Existing work in this area, however, is limited in scope. In moderate-to-severe TBI, Carmichael et al. (2023) conducted a network analysis of HADS items in 882 individuals who had received inpatient rehabilitation, identifying worry and difficulty relaxing as the most central symptoms at one-year follow-up. In mTBI, a meta-analysis pooling six cross-sectional symptom networks similarly identified concentration difficulty and slowed thinking as most central, albeit with substantial between-study heterogeneity (Shi et al., 2026). Collectively, however, this literature leaves two critical questions unanswered.

First, every included sample was recruited through inpatient rehabilitation, military service, or sport-related concussion clinics, capturing only individuals whose injuries were severe enough, or occurred in a context visible enough, to reach clinical attention; this excludes the large share of TBI, particularly mTBI, that never reaches medical care, as noted above. Thus, many studies use self-report questions to retrospectively identify those in the general population that have experienced a TBI (Anstey et al., 2004; Silver et al., 2001; Smith et al., 2021). Second, and more fundamentally, neither study included a matched non-TBI comparison group, so it is impossible to tell whether these centrality patterns reflect a symptom architecture specific to TBI, or simply the general architecture of anxiety and depression symptoms that would emerge in any sample. No study to date has examined mental health symptom networks in a general-population sample of people with TBI, nor benchmarked such a network against a demographically and cognitively matched non-TBI group — a comparison essential for adjudicating between these two explanations for the elevated mental health burden following TBI.

The present study applied a network approach to examine mental health symptoms in individuals reporting TBI within a general population sample (Skilbeck et al., 2020), using a non-TBI sample matched on the demographic and cognitive factors described above. Symptom networks were estimated for each group and compared using standard metrics, with sensitivity analyses repeating this comparison in an independently matched sample and a representative sample.

If TBI alters how mood symptoms interact, rather than simply increasing their severity, this should manifest as structural differences between TBI and non-TBI networks. Specifically, psychomotor and depression-related symptoms (e.g. reduced enjoyment, diminished positive affect) were expected to be more central in the TBI network. The TBI network was also hypothesised to show greater global strength, reflecting a more densely interconnected symptom structure, alongside overall structural differences between groups. At the symptom level, “feeling slowed down,” “reduced enjoyment,” and “low cheerfulness” were expected to show higher bridge EI (between anxiety symptoms and depression symptoms) in the TBI group. This is further supported by meta-analytic evidence that slowed thinking and concentration difficulty are the most central symptoms in mTBI networks (Shi et al., 2026). These predictions were informed by evidence linking TBI to anhedonia and loss of interest, which may reflect transdiagnostic processes spanning anxiety and depression (Arora et al., 2026; Auclair-Pilote et al., 2021; Delmonico et al., 2022; Powell et al., 2019).

Because exploratory network analyses can generate a vast number of statistically defensible yet conceptually ambiguous interpretations, recent guidelines stress the importance of embedding them within a clear theoretical framework. Accordingly, the study design, hypotheses and analysis plan were preregistered prior to data analysis (Lass et al., 2023). Preregistration is available on the Open Science Framework (https://osf.io/jvb97/overview?view_only=29b71dd348e84cbeb9f5852e55f74093).

## Methods

We follow guidelines for transparent reporting of psychological network analyses in cross-sectional data (Burger et al., 2023). Data and measures are available upon request from https://cam-can.mrc-cbu.cam.ac.uk/dataset/. Analysis code is available on the Open Science Framework alongside the preregistration. Data were analysed using the R statistical software environment, version 4.5.2 (R Core Team, 2025).

### Ethics

The Cambridge Centre for Ageing and Neuroscience (CamCAN) study was approved by the Cambridgeshire 2 Research Ethics Committee (reference 10/H0308/50) and conducted in accordance with the principles of the Declaration of Helsinki. Written informed consent was obtained from all participants prior to participation

### Participants

Data collection and sharing for this project was provided by the Cambridge Centre for Ageing and Neuroscience (CamCAN). CamCAN funding was provided by the UK Biotechnology and Biological Sciences Research Council (grant number BB/H008217/1), together with support from the UK Medical Research Council and University of Cambridge, UK. Full recruitment methodology can be found in Shafto et al. (2014).

The sample included 2701 individuals, 309 of whom reported experiencing a head injury in which they lost consciousness. Participants were removed if they were diagnosed with any neurodegenerative disease or brain injury other than TBI (n = 169), were missing HADS scores (n = 91), flagged during the testing as “in doubt” (e.g. they did not understand the instructions; n = 119), responded “don’t know” to whether or not they had had a head injury (n = 129) or were missing relevant sample-matching variables (n = 29). Thus, the final sample included 2279 individuals, 267 of whom reported experiencing a head injury in which they lost consciousness, these individuals constitute the TBI group.

The ratio of TBI (n = 267) to non-TBI participants (n = 2,012) in the eligible CamCAN pool was highly imbalanced. Thus, a 1:1 matched comparison sample was constructed using the MatchIt package (Ho et al., 2011) in R (version 4.5.2; R Core Team, 2025) and so 1745 participants were not used in the analysis. Non-TBI participants were matched to TBI participants without replacement, using nearest-neighbour matching on a propensity score estimated via logistic regression from age, education (years) and premorbid intelligence (Spot-the-Word score), with exact matching applied to sex and ethnicity (dummy coded such that 1= white and 0=non-white due to the large proportion of individuals with white ethnic background). No calliper restriction was imposed; matched pairs showed close correspondence on the propensity score itself (median within-pair difference < 0.001), though individual covariates were not all constrained to be closely matched within every pair, which balance diagnostics were used to verify.

### Measures

Symptoms of anxiety and depression were assessed using the Hospital Anxiety and Depression Scale (Zigmond & Snaith, 1983), a self-report measure of affective distress. The scale consists of 14 items rated on four-point response scales (0–3), with higher scores reflecting greater severity and each score referring to the participant’s previous week. The HADS scores form separate anxiety and depression subscales with score ranges of 0–21. Although these subscales are commonly interpreted independently, research has suggested that HADS responses may also reflect a broader general distress factor (Schönberger & Ponsford, 2010), thus the subscale scores can be combined to give a total distress score ranging from 0–42. The measure has demonstrated validity in TBI samples, including the ability to differentiate individuals with clinically diagnosed affective disorders (Whelan-Goodinson et al., 2009).

### Analysis

#### Estimation Method

Network models were estimated separately for the TBI and non-TBI groups using the bootnet package in R (Epskamp et al., 2018). Due to the ordinal nature of HADS items and the tendency for item scores to skew towards 0, we chose to estimate Gaussian graphical models (GGMs) using spearman correlations. This method is preferred over polychoric correlations as there is evidence that polychoric correlations provide greater false-positive rates when the underlying data have few categories and high skew (Johal & Rhemtulla, 2023). We used the ggmModSelect algorithm, a non-regularized stepwise model-search method using the Extended Bayesian Information Criterion (EBIC) that estimates connection strength between symptoms without applying shrinkage to edge weights (Isvoranu & Epskamp, 2023). Given our focus on network comparison, we avoided overly strong regularization, while still encouraging sparsity to retain only the most reliable edges.

#### Edge-Weight Accuracy

To assess the precision of estimated edge weights, nonparametric bootstrapping with 2,000 resamples was conducted separately for each network. Bootstrapped confidence intervals were computed for all edge weights and visualised using edge-weight accuracy plots. Narrow confidence intervals indicate greater precision in the estimated association, whereas wide intervals reflect greater uncertainty in the magnitude of the edge and warrant cautious interpretation. Due to our network estimation procedure, some edges may be set to zero in some bootstrap samples; edges that are frequently excluded across resamples should be interpreted as less stable and potentially sample dependent.

#### Stability of Centrality Measures

The stability of centrality estimates was evaluated using case-dropping bootstrapping with 2,000 resamples, whereby increasing proportions of participants (cases) were randomly removed and the network re-estimated. The centrality stability (CS) coefficient was computed for EI and BEI. CS values < .25 were interpreted as indicating poor stability and centrality estimates were not interpreted in such cases. CS ≥ .25 or higher were considered minimally acceptable, with values of ≥.50 indicating good stability (Johal & Rhemtulla, 2023).

#### Network Description

To describe the topology of HADS symptom networks across groups, we report the average edge weight in each network, as well as respective network density, with >40% of possible edges present considered to be a dense network (Johal & Rhemtulla, 2023). Low network density (<40% of possible edges) indicates that relatively few symptom pairs exhibit unique associations whilst high network density (>40% of possible edges) indicates that many symptom pairs remain conditionally associated. Low density suggests that associations between symptoms are largely accounted for by shared variance, resulting in a more weakly coupled system high network density whilst densely connected networks are thought to reflect stronger coupling among symptoms, increasing the potential for symptom co-activation and mutually reinforcing feedback processes (Borsboom, 2017).

#### Centrality Indices

To quantify how strongly each symptom was directly connected to other symptoms in the network, expected influence (the sum of signed edge weights for each node) and bridge expected influence (the sum of signed edge weights for each nodes across pre-defined communities of nodes) were computed for each network. Higher EI values indicate symptoms that are more strongly conditionally associated with other symptoms overall whereas higher BEI values identify symptoms that may act as bridges between anxiety and depression communities. BEI community membership was defined a priori based on the HADS anxiety and depression subscales.

#### Group Comparison

Between-group differences in network properties were evaluated for the TBI and non-TBI networks (described above) using the Network Comparison Test (NCT; van Borkulo et al., 2023). The NCT is a permutation-based procedure that evaluates whether observed differences in network structure or global strength are greater than would be expected by chance. Because the TBI and non-TBI groups comprised different participants, the independent-samples implementation of the NCT was used (paired = FALSE). The test was performed on the matched samples used to estimate the networks displayed in Figure 2. Networks were re-estimated at each of the 5,000 permutations using the same Spearman correlation-based ggmModSelect procedure as the primary analysis. Differences in individual edge weights (test.edges) and node expected influence (test.centrality) were not evaluated. Matching was used to construct comparable TBI and non-TBI samples prior to network estimation; matching weights and subclass membership were not incorporated into the permutation procedure.

## Results

### Final Sample Size

The final sample comprised of 267 participants who reported a head injury involving loss of consciousness (TBI group) and a matched comparison sample of 267 participants who did not report a head injury (non-TBI group). Matching was performed on age, sex, years of education, ethnicity and Spot-the-Word score (estimate of premorbid IQ; Table 1).

**Table 1.** Sample Descriptives.

|  |  | **TBI (n = 267)** |  | **Matched Sample (n = 267)** |  |
|  |  | *Mean* | *SE* | *Mean* | *SE* |
|---|---|---|---|---|---|
| **HADS** | *Total* | 8.73 | 0.34 | 7.98 | 0.31 |
|  | *Anxiety* | 5.27 | 0.21 | 5.0 | 0.20 |
|  | *Depression* | 3.47 | 0.18 | 2.91 | 0.17 |
| **Age** |  | 57.70 | 1.26 | 56.93 | 1.28 |
| **Education (Years)** |  | 14.08 | 0.20 | 14.24 | 0.18 |
| **Spot-the-word** |  | 51.41 | 0.45 | 51.33 | 0.50 |
| **Number of Times** |  | 1.30 | 0.05 |  |  |
| **Age at Injury** |  | 25.50 | 1.24 |  |  |
| **Time Since Injury** |  | 32.02 | 1.24 |  |  |
|  |  | *Count (n)* | *Proportion (%)* | *Count (n)* | *Proportion (%)* |
| **Sex** | *Male* | 150 | 56.18 | 150 | 56.18 |
|  | *Female* | 117 | 43.82 | 117 | 43.82 |
| **Ethnicity** | *White* | 258 | 96.63 | 258 | 96.63 |
|  | *Asian or Asian British* | 3 | 1.12 | 3 | 1.12 |
|  | *Black or Black British* | 0 | 0.00 | 1 | 0.37 |
|  | *Mixed* | 3 | 1.12 | 1 | 0.37 |
|  | *Other ethnic group* | 2 | 0.75 | 3 | 1.12 |
|  | *No answer / Prefer not to Answer* | 1 | 0.37 | 1 | 0.37 |
| **Unconscious > 2 hrs** | *Yes* | 43 | 16.10 |  |  |
|  | *No* | 224 | 83.90 |  |  |

### Matched Sample

Prior to matching, standardized mean differences between the TBI and non-TBI groups were small to moderate for age (SMD = −0.046), education (SMD = −0.047) and Spot-the-Word score (SMD = 0.012) and larger for sex (SMD = 0.273) and ethnicity (SMD = 0.147), reflecting the unequal composition of the two groups in the full sample. Following matching, sex and ethnicity were balanced exactly (SMD = 0.000, variance ratio = 1.00 for both) and the remaining continuous variables showed minimal residual imbalance (age: SMD = 0.037; education: SMD = −0.049; Spot-the-Word: SMD = 0.011). All five matching variables met the conventional threshold of |SMD| < 0.10 following matching and no variance ratio fell outside the recommended 0.5–2.0 range (largest post-matching SMD = 0.049, for education). These diagnostics indicate that matching achieved good covariate balance between the TBI and non-TBI groups (see supplementary material S13 for the full pre/post Love plot). Although propensity-score matches were close overall, individual pairs occasionally differed substantially on a single raw covariate (e.g. age) despite similar composite propensity scores; standardized mean differences and variance ratios were therefore used to confirm balance on each matching variable independently, rather than relying on propensity-score proximity alone.

### HADS Score Comparisons

To investigate the differences in HADS scores between individuals with TBI and the matched sample, regression models were constructed in which age, sex, ethnicity, education and spot-the-word scores were controlled for. For the HADS total distress score, TBI was not a significant predictor (β = .07, 95% CI [-0.15, 1.64], t_(527)_ = 1.64, p = .102). For the HADS Anxiety subscale, TBI was not a significant predictor (β = .03, 95% CI [-0.33, 0.77], t_(527)_ = 0.78, p = .435). For the HADS Depression subscale, TBI was a significant predictor (β = .09, 95% CI [0.04, 1.00], t_(527)_ = 2.14, p = .033), accounting for 0.70% (adjusted R^2^ = 0.007) of the variance as part of a model that accounted for 2.30% of the variance (adjusted R^2^ = 0.023; F_(6,527)_ = 4.58, p = 0.033; Figure 1).

**Figure 1.**
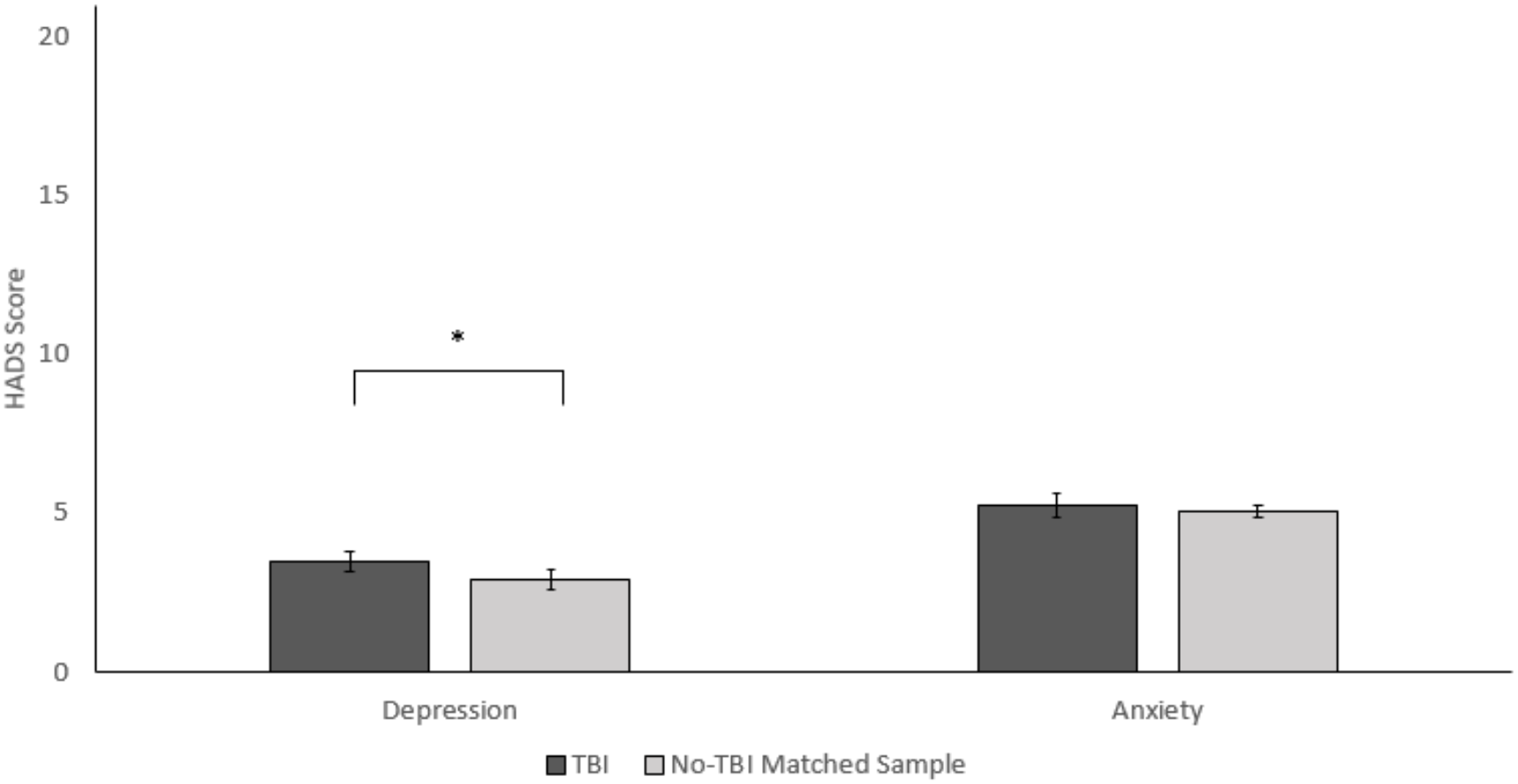
HADS subscale mean average scores for a sample of individuals that self-report a head injury (TBI; n = 267) and a sample matched on age, sex, ethnicity, education and spot-the-word scores.

### Stability and Accuracy

Bootstrap confidence intervals were wide for many edges in both networks (Supplement figures S1-S2), indicating some uncertainty in the precise magnitude of individual associations. Both the TBI network and the non-TBI network had four edges each excluded from bootstrapped network estimation >50% of the time. Due to instability in edge weight estimates revealed by bootstrapping, interpretations will focus on overall network organisation rather than specific edge estimates.

Centrality stability for EI exceeded the preregistered minimum threshold of .25 in both the TBI (CS = .35) and non-TBI (CS = .51) networks, indicating acceptable robustness to case removal and acceptable stability of centrality estimates. Centrality stability for BEI exceeded the preregistered minimum threshold in the non-TBI network (CS = .35), but not in the TBI network (CS = .20). As such, we cannot confidently interpret BEI estimates, nor can we compare BEI of symptoms across networks. As such, BEI will not be reported (BEI bootstrapping and centrality plots are available in the Supplement, figures S6-S8).

### Network Visualisation

Symptom networks were estimated separately for the TBI and non-TBI groups. Figure 2 displays the estimated TBI and non-TBI networks respectively, in which nodes represent individual HADS symptoms and edges represent partial correlations between symptoms after controlling for all other symptoms in the network. Positive conditional associations are shown by solid edges, with thicker edges indicating stronger associations.

**Figure 2.**
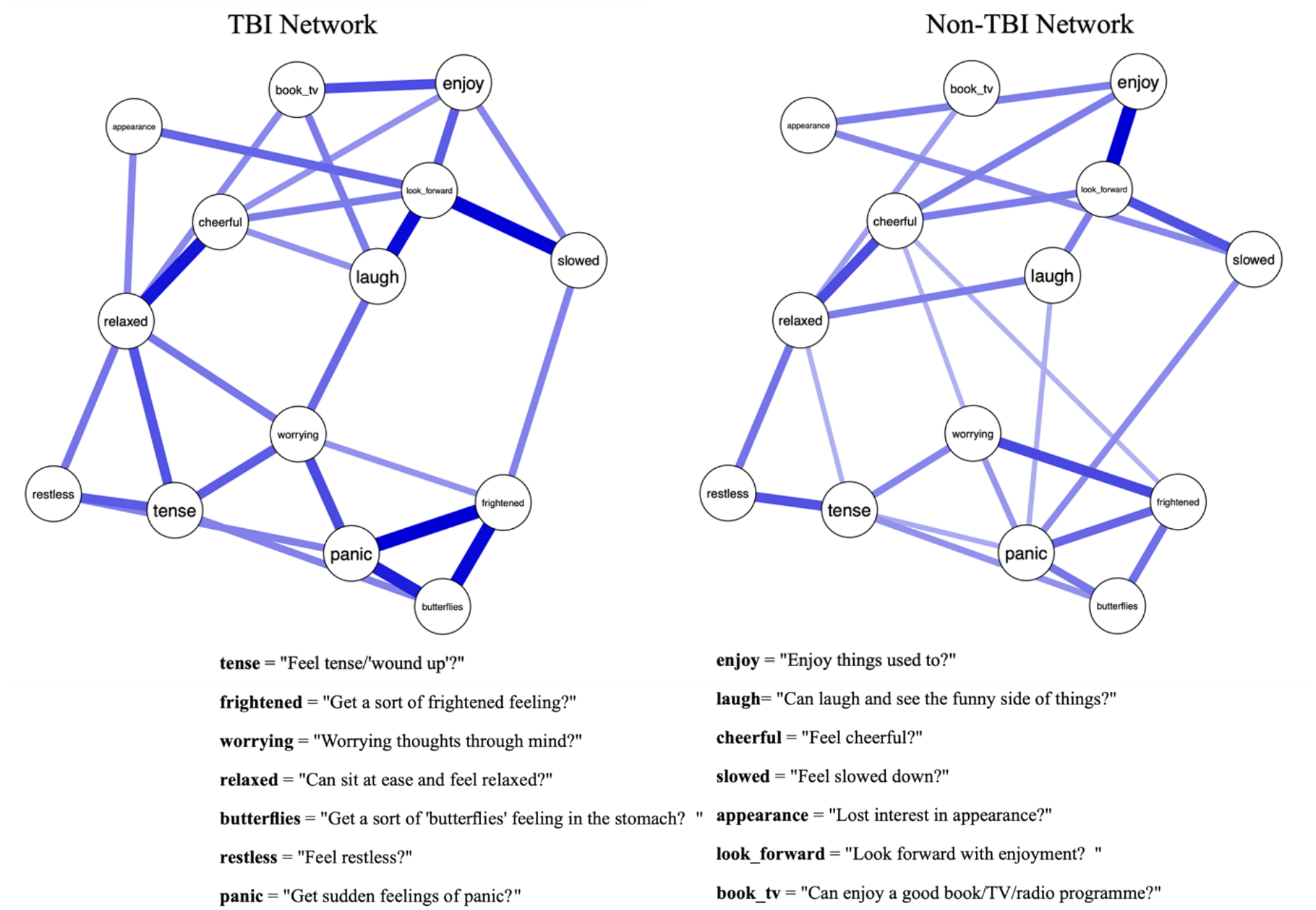
Partial correlation networks of HADS symptoms for TBI and non-TBI groups. Circles (nodes) represent HADS items and lines (edges) represent estimated positive conditional associations between items. Edge thickness corresponds to association strength. Networks were plotted using identical layouts and scaling parameters. Networks are undirected and do not imply causal relations.

Network visualisations were generated using the spring layout algorithm. To ensure direct visual comparability between groups, node placement was fixed across plots by estimating the layout from one network and reusing those coordinates for the second network. Edge scaling parameters were held constant by specifying identical minimum and maximum values. The maximum edge weight was defined as the largest absolute edge value observed across both networks, preventing differential rescaling and ensuring that edge thickness reflected the same magnitude range in each plot.

### Network Density

The TBI network had an average edge weight of .059 and a density of 29.67% (27 of 91 possible edges). The non-TBI network had an average edge weight of .056 and a density of 27.47% (25 of 91 possible edges) — implying similar sparsity for both networks. This indicates that both networks were relatively sparse relative to pre-specified thresholds (Johal & Rhemtulla, 2023) and the edges that were present were generally small in magnitude.

### EI

EI profiles were broadly similar across the TBI and matched non-TBI networks, with a common subset of symptoms ranking among the most central nodes in both groups. In particular, “relaxed” and “look forward”, two preregistered nodes of interest, exhibited relatively high EI within both networks (Figure 3).

**Figure 3.**
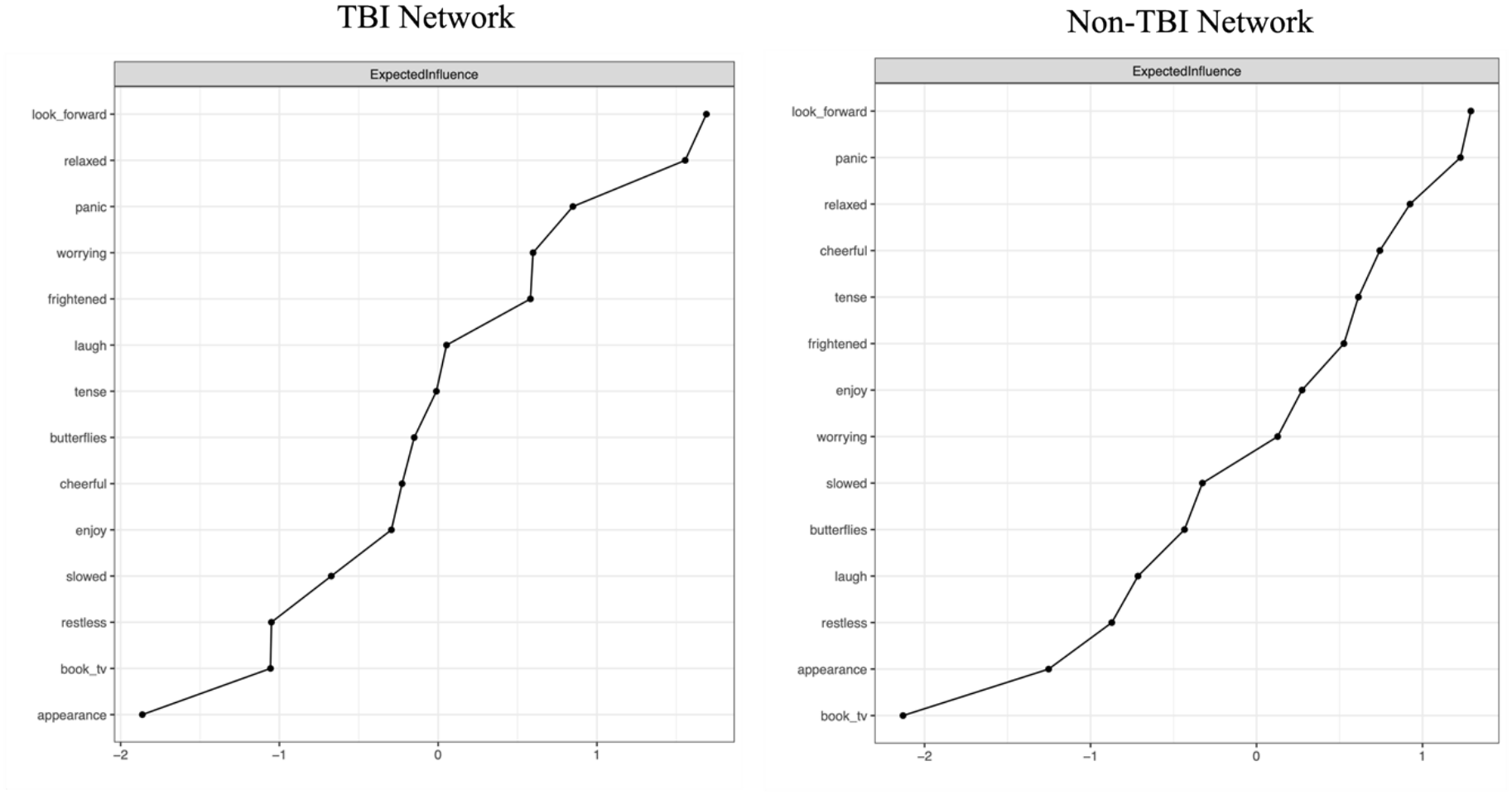
z-scored 1-step EI for the TBI and non-TBI groups

We preregistered the prediction that psychomotor- and depression-related symptoms (“relaxed”, “book_tv”, “laugh”, “enjoy” and “look_forward”) would occupy more central positions in the TBI network. Visual inspection of the EI profiles showed that several of these symptoms ranked highly within the TBI network. However, only minor differences in node rankings were observed across the two networks, with no clear evidence of substantial shifts in symptom prominence (Table 2; Figure 3). Because EI values were standardised separately within each network, differences in z-scored EI should not be interpreted as evidence of greater absolute influence in one group than the other.

**Table 2.** z-scored 1-step EI.

| Node | TBI | nonTBI |
|---|---|---|
| appearance | -1.8633968 | -1.2526332 |
| book_tv | -1.0560546 | -2.1298445 |
| butterflies | -0.1506499 | -0.4340802 |
| cheerful | -0.2271667 | 0.74290744 |
| enjoy | -0.2945493 | 0.2742411 |
| frightened | 0.58122877 | 0.52646309 |
| laugh | 0.05285939 | -0.7142906 |
| look_forward | 1.68968549 | 1.29143105 |
| panic | 0.84884501 | 1.22840564 |
| relaxed | 1.55609738 | 0.92486376 |
| restless | -1.0502474 | -0.8720434 |
| slowed | -0.6733066 | -0.3261106 |
| tense | -0.0111089 | 0.61374434 |
| worrying | 0.59776413 | 0.12694605 |

Prior work has highlighted relaxation- and worry-related symptoms as potentially important features of TBI symptom networks (Carmichael et al., 2023; Carmichael & Ponsford, 2024). Consistent with these studies, “relaxed” and “worrying” ranked among the more central symptoms within the TBI network. However, both symptoms also occupied similar relative positions in the matched non-TBI network. Together with the modest stability of the centrality estimates, these findings suggest that node-level differences should be interpreted descriptively rather than as evidence of reliable between-group differences.

### Network Comparison Test

The test of network structure invariance was non-significant (M = .21, p = .9), indicating no evidence that the overall configuration or pattern of symptom associations differed between the TBI and non-TBI networks beyond what would be expected by chance. Global strength (GS), defined as the sum of absolute edge weights, did not differ significantly between groups (TBI GS = 5.39, non-TBI GS = 5.18, *S* = 0.20, *p* = .50).

### Sensitivity Analysis

Although the Network Comparison Test did not identify statistically significant differences in global strength, the TBI network showed numerically higher global strength than the matched non-TBI network, consistent with our preregistered hypothesis. Because the TBI group reported slightly higher depressive symptom scores (accounting for <1% of variance), we conducted two secondary sensitivity analyses to examine whether the primary findings were robust to alternative matching strategies. Specifically, we compared the TBI group with (i) a rematched non-TBI sample additionally matched on total HADS score and (ii) an independent sample representative of the whole CamCAN sample. We note that the first analysis should be interpreted as a robustness check rather than a control for symptom burden, as total HADS is derived from the same questionnaire items used to estimate the symptom networks and matching on this variable may alter the underlying covariance structure. The primary findings were replicated: there were no significant differences in network structure or global strength between the TBI and HADS-matched non-TBI group and network density and mean edge weights remained similar. In contrast, the representative sample showed lower overall connectivity and significantly reduced global strength relative to both matched groups. Centrality estimates were unstable across analyses and should therefore be interpreted cautiously (full results are reported in the Supplementary Materials Analysis S1).

## Conclusions

Research on MHPs following TBI has typically focused on diagnostic categories such as depression and anxiety, rather than interactions between individual symptoms (Briganti et al., 2024). More recent work applies network analytic methods to questionnaire items from widely used measures such as the HADS. For example, Carmichael et al. (2023) reported a densely connected symptom network in a clinical sample with moderate-to-severe TBI, with worry-related symptoms identified as highly central. The present study examined whether similar patterns are evident in a population-based, age-stratified sample of individuals from Cambridgeshire self-reporting a history of TBI involving loss of consciousness.

Compared with a matched non-TBI sample, individuals reporting a TBI showed a modest but statistically significant elevation in depression — though the mean score fell below the threshold typically considered clinically meaningful (Fox et al., 2026) — with no significant difference in anxiety. Network structure and centrality did not differ significantly between groups, suggesting that differences in symptom structure do not account for this elevated depression.

Consistent with our preregistered hypothesis, the TBI network showed descriptively higher global strength and density than the matched non-TBI network, though the Network Comparison Test detected no significant between-group differences, and sensitivity analyses using alternative comparison samples produced a similar non-significant pattern. Any differences in global connectivity should therefore be treated as hypothesis-generating and require confirmation in larger samples. Notably, both the TBI and non-TBI networks showed significantly greater global strength and density than a network representative of the full CamCAN sample, suggesting that demographic and cognitive characteristics common within TBI cohorts — rather than TBI status per se — may drive elevated symptom connectivity. This underscores the importance of controlling for demographic composition when comparing TBI networks with population samples.

At the symptom level, “worrying” and “relaxed” occupied similarly central positions in both networks, and their rankings varied across the sensitivity analyses — consistent with the broader point that node centrality estimates are sample-dependent (Herrera-Bennett & Rhemtulla, 2025). Centrality estimates are also known to be influenced by the underlying factor structure of the measurement instrument (Hallquist et al., 2021): both “worrying” and “relaxed” load strongly on the general distress factor of the HADS (Norton et al., 2013), raising the possibility that their apparent prominence partly reflects the psychometric structure of the scale rather than differences in symptom-symptom interactions. TBI severity may be an important factor in the present results. Participants were drawn from a population-based cohort and self-reported a history of head injury involving loss of consciousness. As the study excluded individuals with substantial impairments that would prevent participation, the sample likely consists predominantly of individuals with mild injuries. Approximately 70–90% of TBIs are classified as mild (Dewan et al., 2018) and such injuries are generally less likely to produce severe long-term functional impairments (Cappa et al., 2011), particularly after extended recovery periods (Karr et al., 2014). This is in contrast to many studies which include hospital samples. Even when individuals with mTBI are included in these studies, they are often underrepresented as many individuals with mTBI do not present at hospital (Nguyen et al., 2016).

Though it is important to note that severity cannot be reliably classified from the available information. Injury mechanism, lesion location, post-traumatic amnesia, acute Glasgow Coma Scale scores and treatment history were not recorded, and the TBI group was defined by retrospective self-report of a head injury involving loss of consciousness rather than by clinical diagnosis, neuroimaging or contemporaneous severity assessment. The mean interval since injury was approximately 32 years (SE = 1.24), introducing substantial potential for recall error and precluding verification of injury characteristics. These features make it difficult to attribute the present HADS symptom patterns specifically to TBI-related neuropathology, and the findings should not be generalised to recently injured individuals, clinically referred populations, or clinically verified cohorts with moderate-to-severe TBI, where different injury profiles and treatment histories may yield different symptom-network structures.

Several further limitations should be acknowledged when interpreting the present results. Firstly, the lack of available power may have reduced sensitivity to detect subtle between-group differences in network structure and global strength, particularly given evidence that the Network Comparison Test is less responsive to small-to-moderate effects (van Borkulo et al., 2023). Secondly, the cross-sectional nature of the study means that the estimated networks cannot speak to temporal or causal relations among symptoms. Future work employing longitudinal network approaches would allow examination of how symptom interactions unfold over time and whether changes in connectivity prospectively relate to the development or persistence of affective difficulties following TBI. Additionally, the use of the HADS, although widely used and comparable with prior research, focusses on symptoms over the past week, restricting conclusions to this narrow timeframe.

A network approach offers a useful framework for examining symptom organisation following TBI. In the present study, however, we found no statistically supported evidence that anxiety and depression symptom networks differed between individuals with TBI and a carefully matched non-TBI comparison group. Additionally, the present study offers a cautious counterpoint to current network perspectives on mood disorders in TBI. Existing work has emphasised the relative prominence of symptoms such as worry and difficulties relaxing as potential pathways linking TBI to affective difficulties. Although our results broadly mirrored this pattern, variability across analyses, non-significant network invariance tests and the potential influence of the HADS factor structure highlight the need for caution when interpreting claims that symptom configurations differ meaningfully between TBI and non-TBI populations. Future studies should consider the demographic constitution of the sample when comparing networks for TBI populations as the present study highlights the role these play in influencing network structures.

## Data availability statement

Data collection and sharing for this project was provided by the Cambridge Centre for Ageing and Neuroscience (CamCAN). The data that support the findings of this study are available from https://cam-can.mrc-cbu.cam.ac.uk/dataset/.

## Funding statement

Toby Engelking was supported by the Economic and Social Research Council under grant ES/P000738/1. CamCAN funding was provided by the UK Biotechnology and Biological Sciences Research Council (grant number BB/H008217/1), together with support from the UK Medical Research Council and University of Cambridge, UK.

## Conflict of interest disclosure

The authors declare no conflicts of interest.

## Ethics approval statement

The CamCAN Study was conducted in compliance with the Helsinki Declaration and has been approved by the local ethics committee, Cambridgeshire 2 Research Ethics Committee (reference: 10/H0308/50; Shafto et al., 2014).

## Patient consent statement

Informed consent was obtained from all participants during the original data collection.

## Permission to reproduce material from other sources

Permission to utilise data from the CamCAN project was obtained via the CamCAN administrator.

## Clinical trial registration

Not applicable

## Notes

### Competing Interest Statement

The authors have declared no competing interest.

## References

Arias de la Torre, J., Vilagut, G., Ronaldson, A., Dregan, A., Ricci-Cabello, I., Hatch, S. L., Serrano-Blanco, A., Valderas, J. M., Hotopf, M., & Alonso, J. (2021). Prevalence and age patterns of depression in the United Kingdom. A population-based study. Journal of Affective Disorders, 279, 164–172. 10.1016/j.jad.2020.09.129

Arora, J., Ossowski, A., Patchell, A., Jamison, K. W., Kuceyeski, A., Singh, J., Garetti, J., Cappillo, M., Hamill, L., Blunt, E., Kaunzner, U. W., Winchell, R., Yee-Oleksy, S., Khedr, S., Dams-O’Connor, K., Schiff, N. D., Liston, C., Shah, S., & Jaywant, A. (2026). Depression symptoms associated with clinical symptoms, disability, and functional connectivity after traumatic brain injury. The Journal of Neuropsychiatry and Clinical Neurosciences, 38(1), 93–98. 10.1176/appi.neuropsych.20240262

Auclair-Pilote, J., Lalande, D., Tinawi, S., Feyz, M., & de Guise, E. (2021). Satisfaction of basic psychological needs following a mild traumatic brain injury and relationships with post-concussion symptoms, anxiety, and depression. Disability and Rehabilitation, 43(4), 507–515. 10.1080/09638288.2019.1630858

Ayton, A., Spitz, G., Hicks, A. J., & Ponsford, J. (2024). Mental and Physical Health Comorbidities in Traumatic Brain Injury: A Non-TBI Controls Comparison. Archives of Physical Medicine and Rehabilitation, 105(7), 1355–1363. 10.1016/j.apmr.2024.03.005

Batty, G. D., Der, G., Macintyre, S., & Deary, I. J. (2006). Does IQ explain socioeconomic inequalities in health? Evidence from a population based cohort study in the west of Scotland. BMJ, 332(7541), 580–584. 10.1136/bmj.38723.660637.AE

Blennow, K., Brody, D. L., Kochanek, P. M., Levin, H., McKee, A., Ribbers, G. M., Yaffe, K., & Zetterberg, H. (2016). Traumatic brain injuries. Nature Reviews Disease Primers, 2(1), 16084. 10.1038/nrdp.2016.84

Borsboom, D., & Cramer, A. O. J. (2013). Network Analysis: An Integrative Approach to the Structure of Psychopathology. Annual Review of Clinical Psychology, 9(1), 91–121. 10.1146/annurev-clinpsy-050212-185608

Briganti, G., Scutari, M., Epskamp, S., Borsboom, D., Hoekstra, R. H. A., Golino, H. F., Christensen, A. P., Morvan, Y., Ebrahimi, O. V., Costantini, G., Heeren, A., Ron, J. de, Bringmann, L. F., Huth, K., Haslbeck, J. M. B., Isvoranu, A.-M., Marsman, M., Blanken, T., Gilbert, A., … McNally, R. J. (2024). Network analysis: An overview for mental health research. International Journal of Methods in Psychiatric Research, 33(4), e2034. 10.1002/mpr.2034

Bringmann, L. F., Elmer, T., Epskamp, S., Krause, R. W., Schoch, D., Wichers, M., Wigman, J. T. W., & Snippe, E. (2019). What do centrality measures measure in psychological networks? Journal of Abnormal Psychology, 128(8), 892–903. 10.1037/abn0000446

Burger, J., Isvoranu, A.-M., Lunansky, G., Haslbeck, J. M. B., Epskamp, S., Hoekstra, R. H. A., Fried, E. I., Borsboom, D., & Blanken, T. F. (2023). Reporting standards for psychological network analyses in cross-sectional data. Psychological Methods, 28(4), 806–824. 10.1037/met0000471

Carmichael, J., Hicks, A. J., Gould, K. R., Spitz, G., & Ponsford, J. (2023). Network analysis of anxiety and depressive symptoms one year after traumatic brain injury. Psychiatry Research, 326, 115310. 10.1016/j.psychres.2023.115310

Chen, F., Zhao, X., Qian, X., Wang, W., Zhou, Y., & Xu, J. (2025). Relationships among sleep quality, anxiety, and depression among Chinese nurses: A network analysis. Journal of Affective Disorders, 389, 119587. 10.1016/j.jad.2025.119587

Choi, Y., Kim, E. Y., Sun, J., Kim, H.-K., Lee, Y. S., Oh, B.-M., Park, H. Y., & Leigh, J.-H. (2022). Incidence of Depression after Traumatic Brain Injury: A Nationwide Longitudinal Study of 2.2 Million Adults. Journal of Neurotrauma, 39(5–6), 390–397. 10.1089/neu.2021.0111

Chua, Y. W., Schlueter-Mistry, D., Pearce, A., Sharp, H., & Taylor-Robinson, D. (2024). OP03 Socioeconomic differences in the development of mental health difficulties over childhood: A longitudinal analysis using the UK millennium cohort study. J Epidemiol Community Health, 78(Suppl 1), A2–A2. 10.1136/jech-2024-SSMabstracts.3

Corfield, A. R., MacKay, D. F., & Pell, J. P. (2016). Association between trauma and socioeconomic deprivation: A registry-based, Scotland-wide retrospective cohort study of 9,238 patients. Scandinavian Journal of Trauma, Resuscitation and Emergency Medicine, 24(1), 90. 10.1186/s13049-016-0275-7

Dehbozorgi, M., Maghsoudi, M. R., Mohammadi, I., Firouzabadi, S. R., Mohammaditabar, M., Oraee, S., Aarabi, A., Goodarzi, M., Shafiee, A., & Bakhtiyari, M. (2024). Incidence of anxiety after traumatic brain injury: A systematic review and meta-analysis. BMC Neurology, 24(1), 293. 10.1186/s12883-024-03791-0

Delmonico, R. L., Theodore, B. R., Sandel, M. E., Armstrong, M. A., & Camicia, M. (2022). Prevalence of depression and anxiety disorders following mild traumatic brain injury. PM&R, 14(7), 753–763. 10.1002/pmrj.12657

Demellweek, C., Baldwin, T., Appleton, R., & Al-Kharusi, A. (2002). A prospective study and review of pre-morbid characteristics in children with traumatic brain injury. Pediatric Rehabilitation, 5(2), 81–89. 10.1080/136384902320807194

Dewan, M. C., Rattani, A., Gupta, S., Baticulon, R. E., Hung, Y.-C., Punchak, M., Agrawal, A., Adeleye, A. O., Shrime, M. G., Rubiano, A. M., Rosenfeld, J. V., & Park, K. B. (2018). Estimating the global incidence of traumatic brain injury. Journal of Neurosurgery, 130(4), 1080–1097. 10.3171/2017.10.JNS17352

Epskamp, S., Borsboom, D., & Fried, E. I. (2018). Estimating psychological networks and their accuracy: A tutorial paper. Behavior Research Methods, 50(1), 195–212. 10.3758/s13428-017-0862-1

Ferrari, A. J., Somerville, A. J., Baxter, A. J., Norman, R., Patten, S. B., Vos, T., & Whiteford, H. A. (2013). Global variation in the prevalence and incidence of major depressive disorder: A systematic review of the epidemiological literature. Psychological Medicine, 43(3), 471–481. 10.1017/S0033291712001511

Fox, T., Samiotis, A., Ponsford, J., Spitz, G., & Carmichael, J. (2026). Interpreting the Hospital Anxiety and Depression Scale (HADS) for individuals with traumatic brain injury: Clinical correlates and empirical severity cutoffs. Psychological Assessment, 38(3), 220–234. 10.1037/pas0001436

Fried, E. I., & Nesse, R. M. (2015). Depression sum-scores don’t add up: Why analyzing specific depression symptoms is essential. BMC Medicine, 13(1), 72. 10.1186/s12916-015-0325-4

Fried, E. I., van Borkulo, C. D., Cramer, A. O. J., Boschloo, L., Schoevers, R. A., & Borsboom, D. (2017). Mental disorders as networks of problems: A review of recent insights. Social Psychiatry and Psychiatric Epidemiology, 52(1), 1–10. 10.1007/s00127-016-1319-z

Gardner, A., & Zofante, R. (2016). Neuroepidemiology of traumatic brain injury. In Handbook of Clinical Neurology (Vol. 138, pp. 207–223). Elsevier. 10.1016/B978-0-12-802973-2.00012-4

Ho, D. E., Imai, K., King, G., & Stuart, E. A. (2011). MatchIt: Nonparametric Preprocessing for Parametric Causal Inference. Journal of Statistical Software, 42(8). 10.18637/jss.v042.i08

Howlett, J. R., Nelson, L. D., & Stein, M. B. (2022). Mental Health Consequences of Traumatic Brain Injury. *Biological Psychiatry*, Traumatic Brain Injury and Mental Health, 91(5), 413–420. 10.1016/j.biopsych.2021.09.024

Humphries, T. J., Ingram, S., Sinha, S., Lecky, F., Dawson, J., & Singh, R. (2020). The effect of socioeconomic deprivation on 12 month Traumatic Brain Injury (TBI) outcome. Brain Injury, 34(3), 343–349. 10.1080/02699052.2020.1715481

Isvoranu, A.-M., Epskamp, S., & Cheung, M. W.-L. (2021). Network models of posttraumatic stress disorder: A meta-analysis. Journal of Abnormal Psychology, 130(8), 841–861. 10.1037/abn0000704

James, S. L., Theadom, A., Ellenbogen, R. G., Bannick, M. S., Montjoy-Venning, W., Lucchesi, L. R., Abbasi, N., Abdulkader, R., Abraha, H. N., Adsuar, J. C., Afarideh, M., Agrawal, S., Ahmadi, A., Ahmed, M. B., Aichour, A. N., Aichour, I., Aichour, M. T. E., Akinyemi, R. O., Akseer, N., … Murray, C. J. L. (2019). Global, regional, and national burden of traumatic brain injury and spinal cord injury, 1990–2016: A systematic analysis for the Global Burden of Disease Study 2016. The Lancet Neurology, 18(1), 56–87. 10.1016/S1474-4422(18)30415-0

Johal, S. K., & Rhemtulla, M. (2023). Comparing Estimation Methods for Psychometric Networks With Ordinal Data. Psychological Methods, 28(6), 1251–1272. 10.1037/met0000449

Lass, A. N. S., Jordan, D. G., & Winer, E. S. (2023). Using theory to guide exploratory network analyses. Journal of Clinical Psychology, 79(2), 531–540. 10.1002/jclp.23432

Lawrence, T., Helmy, A., Bouamra, O., Woodford, M., Lecky, F., & Hutchinson, P. J. (2016). Traumatic brain injury in England and Wales: Prospective audit of epidemiology, complications and standardised mortality. BMJ Open, 6(11), e012197. 10.1136/bmjopen-2016-012197

Martín-Merino, E., Ruigómez, A., Wallander, M.-A., Johansson, S., & García-Rodríguez, L. A. (2010). Prevalence, incidence, morbidity and treatment patterns in a cohort of patients diagnosed with anxiety in UK primary care. Family Practice, 27(1), 9–16. 10.1093/fampra/cmp071

Nguyen, R., Fiest, K. M., McChesney, J., Kwon, C.-S., Jette, N., Frolkis, A. D., Atta, C., Mah, S., Dhaliwal, H., Reid, A., Pringsheim, T., Dykeman, J., & Gallagher, C. (2016). The International Incidence of Traumatic Brain Injury: A Systematic Review and Meta-Analysis. Canadian Journal of Neurological Sciences, 43(6), 774–785. 10.1017/cjn.2016.290

Perry, D. C., Sturm, V. E., Peterson, M. J., Pieper, C. F., Bullock, T., Boeve, B. F., Miller, B. L., Guskiewicz, K. M., Berger, M. S., Kramer, J. H., & Welsh-Bohmer, K. A. (2016). Association of traumatic brain injury with subsequent neurological and psychiatric disease: A meta-analysis. Journal of Neurosurgery, 124(2), 511–526. 10.3171/2015.2.JNS14503

Powell, M. R., Brown, A. W., Klunk, D., Geske, J. R., Krishnan, K., Green, C., & Bergquist, T. F. (2019). Injury Severity and Depressive Symptoms in a Post-acute Brain Injury Rehabilitation Sample. Journal of Clinical Psychology in Medical Settings, 26(4), 470–482. 10.1007/s10880-019-09602-w

Santos, C. F., Medeiros, A. B., Gomes, R., & Descalço, N. (2021). Neuropsychiatric complications of traumatic brain injury. European Psychiatry, 64(S1), S251–S251. 10.1192/j.eurpsy.2021.674

Schönberger, M., & Ponsford, J. (2010). The factor structure of the Hospital Anxiety and Depression Scale in individuals with traumatic brain injury. Psychiatry Research, 179(3), 342–349. 10.1016/j.psychres.2009.07.003

Shafto, M. A., Tyler, L. K., Dixon, M., Taylor, J. R., Rowe, J. B., Cusack, R., Calder, A. J., Marslen-Wilson, W. D., Duncan, J., Dalgleish, T., Henson, R. N., Brayne, C., Matthews, F. E., & Cam-CAN. (2014). The Cambridge Centre for Ageing and Neuroscience (Cam-CAN) study protocol: A cross-sectional, lifespan, multidisciplinary examination of healthy cognitive ageing. BMC Neurology, 14, 204. 10.1186/s12883-014-0204-1

Skilbeck, C., Thomas, M., & Holm, K. (2020). Predicting mood outcome following traumatic brain injury (TBI): PTA & demographic variables. Brain Impairment, 21(1), 65–85. 10.1017/BrImp.2019.13

Trefan, L., Houston, R., Pearson, G., Edwards, R., Hyde, P., Maconochie, I., Parslow, R. C., & Kemp, A. (2016). Epidemiology of children with head injury: A national overview. 10.1136/archdischild-2015-308424

van Borkulo, C. D., van Bork, R., Boschloo, L., Kossakowski, J. J., Tio, P., Schoevers, R. A., Borsboom, D., & Waldorp, L. J. (2023). Comparing network structures on three aspects: A permutation test. Psychological Methods, 28(6), 1273–1285. 10.1037/met0000476

Weich, S., Nazroo, J., Sproston, K., McMANUS, S., Blanchard, M., Erens, B., Karlsen, S., King, M., Lloyd, K., Stansfeld, S., & Tyrer, P. (2004). Common mental disorders and ethnicity in England: The EMPIRIC Study. Psychological Medicine, 34(8), 1543–1551. 10.1017/S0033291704002715

Whelan-Goodinson, R., Ponsford, J., & Schönberger, M. (2009). Validity of the Hospital Anxiety and Depression Scale to assess depression and anxiety following traumatic brain injury as compared with the Structured Clinical Interview for DSM-IV. Journal of Affective Disorders, 114(1), 94–102. 10.1016/j.jad.2008.06.007

Worthington, A., & Wood, R. L. (2018). Apathy following traumatic brain injury: A review. Neuropsychologia, The Contribution of Neuropsychological and Neuroimaging Research to the Definition of the Neurocognitive Correlates of Apathy, 118, 40–47. 10.1016/j.neuropsychologia.2018.04.012

Zigmond, A. S., & Snaith, R. P. (1983). The hospital anxiety and depression scale. Acta Psychiatrica Scandinavica, 67(6), 361–370. 10.1111/j.1600-0447.1983.tb09716.x

